# Spatial modeling reveals collagen IV guided motility as a driver of immune exclusion in immunotherapy-resistant clear cell renal cell carcinoma

**DOI:** 10.64898/2026.12.02.770692

**Authors:** Sadegh Marzban, Linh Giang Ha, Antonio L. Amelio, Brandon J. Manley, Alex C. Soupir, Jeffrey West

## Abstract

The treatment of clear-cell renal cell carcinoma has been revolutionized by the introduction of immune checkpoint inhibitor therapies, but many patients fail due to the development of resistance. Recent evidence indicates that resistance is not merely tumor-intrinsic, but also driven by interactions among tumor cells, immune populations, and the surrounding tumor microenvironment. Spatial computational models, such as agent-based models, are highly suitable to generate and test hypotheses regarding microenvironmental resistance, but are notoriously difficult to calibrate using non-spatial temporal data or single-timepoint spatial multiplex imaging data. Here we develop a parsimonious agent-based model of tumor-immune interactions and introduce a novel method for model calibration to patient samples before and after immunotherapy using spatial statistical measures. We consider three variants of the model: a well-mixed differential equation (assumes that tumor-immune interactions are not spatially dependent), a spatial model of local tumor-immune interactions, and a spatial model of local tumor-immune interactions with environmental-mediated immune exclusion driven by type IV collagen contact guidance. We show that the spatiotemporal dynamics of immunotherapy resistance can only be explained by environmental-mediated immune exclusion driven by collagen, suggesting a target for improving immunotherapy.

## 1 Introduction

Clear-cell renal cell carcinoma (ccRCC) is the most common histologic subtype of kidney cancer among adults, accounting for approximately 75% of RCC cases^1^. The introduction of immune checkpoint inhibitor (ICI) therapies, including agents targeting programmed cell death protein 1 (PD-1) and cytotoxic T-lymphocyte-associated protein 4 (CTLA-4), has substantially improved clinical outcomes for patients with advanced ccRCC^2–4^. However, many patients fail to achieve durable responses or eventually develop resistance, limiting the long-term effectiveness of immunotherapies^5^. Understanding the biological mechanisms that allow tumors to persist despite immune activation therefore remains a critical challenge. Increasing evidence indicates that therapeutic response is shaped not only by tumor-intrinsic properties, but also by interactions among tumor cells, immune populations, and the surrounding tumor microenvironment (TME)^6^.

The TME is a complex ecosystem composed of tumor cells, immune populations, stromal cells, and extracellular matrix (ECM), which collectively influence tumor progression and treatment response^7^. Evidence across prostate-cancer models and lung cancer highlights the role of stromal context in which reactive stroma can shape tumor-cell evolution, while CAF-mediated drug resistance and peristromal niches can support residual disease during targeted therapy^8–10^. The ECM is another active component of the TME, regulating cell adhesion, migration, signaling, and tumor–immune interactions^11^. Its composition and architecture can alter immune-cell trafficking and localization, potentially affecting immune access and treatment response^11–13^. Thus, understanding the TME requires assessing not only cellular composition but also the spatial organization of tumor, immune, and matrix components^14^.

Recent spatial profiling of ccRCC has identified features associated with an immunoresistant microenvironment in tumors sampled after immunotherapy exposure. Compared with immunotherapy-naïve (IO-naïve) primary tumors, immunotherapy-exposed (IO-exposed) tumors showed increased CD8^+^ T-cell abundance and greater spatial autocorrelation of the COL4A1-ITGAV ligand–receptor transcript pair in the stromal compartment^15^. These viable post-treatment tumors provide a clinically relevant setting in which to investigate how resistance-associated changes extend beyond cellular composition to the spatial organization of the tumor microenvironment. Complementary computational work in head and neck squamous cell carcinoma has shown that patient-derived collagen architecture can be incorporated into spatial computational models to test how collagen-guided immune-cell migration alters tumor–immune interactions and immune coverage^16^. Tumor-ECM interactions can remodel collagen signature^17^ and collagen organization can also shape immune-cell access and treatment^18^. These findings motivate further investigation of how ECM architecture, immune-cell localization, and tumor-cell accessibility are spatially coupled in the post-immunotherapy ccRCC microenvironment.

Spatially explicit mathematical models provide a framework for investigating these relationships by connecting local cellular interactions with tissue-scale behavior^19^. Agent-based models (ABMs) represent heterogeneous cells and their interactions with neighboring cells and the surrounding environment, making them well suited for studying cancer progression, therapeutic resistance, and tumor–immune dynamics^20–22^. Some studies have used weighted pair-correlation functions to characterize macrophage–tumor organization in ABM simulations^23^, and topological methods to characterize emergent tumor–immune patterns^24^. Some other studies have combined tumor–immune ABMs with topological analyses of spatial cell distributions to characterize emergent tumor behavior^24, 25^. More broadly, comparisons of spatially explicit and non-spatial or mean-field models across biological systems have demonstrated that local interactions and the spatial correlations they generate can substantially alter predicted population dynamics^26–28^. These studies highlight the importance of accounting explicitly for spatial organization when cellular behavior depends on local neighbors and microenvironmental structure.

Despite these advances, the quantitative relationship among ECM architecture, CD8^+^ T-cell localization, and tumor-cell accessibility in immunotherapy-exposed ccRCC remains incompletely studied. In particular, it is unclear whether prior immunotherapy exposure is associated with altered spatial proximity between CD8^+^ T cells and pan-cytokeratin-positive (PCK^+^) tumor cells, how these differences vary across spatial scales, and whether local collagen organization can help explain the resulting tumor-immune patterns. Addressing these questions may clarify whether increased immune-cell abundance necessarily translates into effective spatial access to tumor cells^29^, and how ECM organization may contribute to differences in tumor–immune positioning following treatment.

Here, we integrate multiplex immunofluorescence imaging, spatial point-pattern analysis, quantitative characterization of collagen architecture, and mechanistic spatial modeling to investigate tumor–immune–ECM organization and potential mechanisms associated with immunotherapy resistance in IO-naive and IO-exposed ccRCC. We quantify treatment-associated differences in tumor–immune spatial organization and use patient-derived ECM measurements to test candidate mechanisms capable of reproducing the observed spatial patterns. Together, this approach links patient-derived spatial measurements with model-based hypotheses about mechanisms that may contribute to immune exclusion within the post-immunotherapy ccRCC microenvironment.

## 2 Methods

### 2.1 Patient Cohorts and Tissue Microarray Samples

Multiplex immunofluorescence tumor microarrays (TMAs) from patients with ccRCC (previously described^15^) were reanalyzed in the present study to investigate tumor–immune–ECM spatial organization. Samples were evaluated across two defined cohorts: the IO cohort and the Sarcomatoid Cohort. The IO cohort consisted of IO-naive samples with no prior immunotherapy exposure and IO-exposed samples obtained following treatment with either ipilimumab–nivolumab or pembrolizumab–axitinib. Ten tissue cores were analyzed per exposure group, comprising five tumor cores and five matched stromal cores. The Sarcomatoid cohort consisted of IO-naive ccRCC samples classified as either sarcomatoid or non-sarcomatoid based on pathological morphology. Two matched tumor–stroma pairs were analyzed in the sarcomatoid group, corresponding to two tumor cores and two stromal cores, whereas five matched tumor–stroma pairs were analyzed in the non-sarcomatoid group, corresponding to five tumor cores and five stromal cores.

### 2.2 Image Processing and Cell Segmentation

Multiplex immunofluorescence images were processed using QuPath (v0.6.0)^30^ to identify and classify individual cells within each TMA core. For each core, an annotation encompassing the tissue region was created to define the analysis area. Cell detection was performed using the DAPI channel, followed by marker-based object classification to distinguish cellular populations.

Marker-specific mean-intensity thresholds were applied to identify positive cells, with manual adjustments performed for individual images to account for staining variability. Only cells classified as single-positive CD8^+^ or single-positive PCK^+^ were retained for the tumor–immune spatial analyses; cells with overlapping or multipositive classifications were excluded. Cell centroid coordinates (X, Y) recorded in micrometers were exported for downstream spatial analyses. Tumor and stromal cores were analyzed separately.

### 2.3 Tumor-Immune Spatial Interaction Analysis

Spatial point-pattern analyses were performed in Python (v3.12.13) using the Multiscale Spatial Analysis (MuSpAn v1.2.5) package^31^. Cell centroid coordinates obtained from QuPath were represented as spatial point patterns to quantify CD8^+^–PCK^+^ organization. For each tissue core, the directed cross-type nearest-neighbor cumulative distribution function (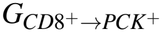(*r*)) was calculated. This function gives the probability that the nearest PCK^+^ cell to a CD8^+^ T cell lies within distance *r*. Lower G-cross values therefore indicate greater CD8^+^–PCK^+^ nearest-neighbor distances at the corresponding spatial scale. For each core, the observed G-cross curve was compared with a corresponding expectation under complete spatial randomness (CSR). Core-level observed and CSR curves were then summarized within each exposure group. Group-level observed curves represent the mean of the five core-specific G-cross curves, with uncertainty shown as ±1 standard error of the mean (SEM). The dashed CSR curves represent the corresponding group means ±1 SEM of the five core-specific CSR expectations. Tumor and stromal regions were analyzed separately.

Under complete spatial randomness (CSR), PCK^+^ cells were modeled as a homogeneous Poisson process with spatial intensity *λ*, defined as

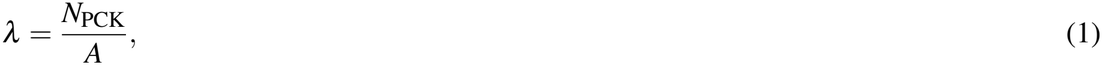

where *N*_PCK_ is the number of single-positive PCK^+^ cells and *A* is the corresponding analysis area. The theoretical cross-nearest-neighbor distribution under CSR is

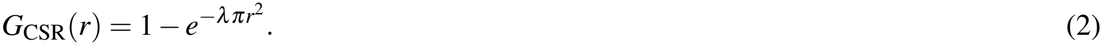

For a given quantile *q*, the corresponding CSR distance was obtained by inverting this relationship:

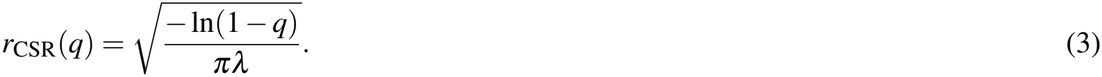

To determine whether CD8^+^–PCK^+^ separation varied across the nearest-neighbor distance distribution, we quantified exclusion at selected distance quantiles. For each tissue core and quantile *q*, the exclusion index was defined as

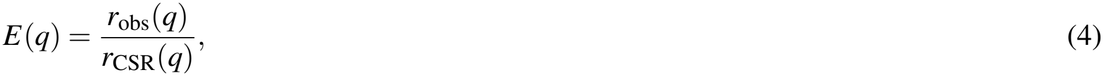

where *r*_obs_(*q*) is the *q*-th quantile of the observed CD8^+^-to-nearest-PCK^+^ distance distribution and *r*_CSR_(*q*) is the corresponding quantile expected under complete spatial randomness (CSR). Thus, *E*(*q*) = 1 corresponds to random mixing, whereas *E*(*q*) *>* 1 indicates greater CD8^+^–PCK^+^ separation than expected under CSR. Exclusion was evaluated at *q* = 0.25, 0.50, 0.75, and 0.90.

For each core, a linear fit of *E*(*q*) across the four quantiles was used to summarize how exclusion changed across the distance distribution. A larger positive slope indicates a stronger increase in exclusion toward the upper tail of the distribution. Overall exclusion was summarized as

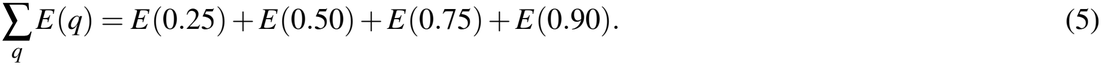

Core-level exclusion profiles, fitted slopes, and overall exclusion were compared between IO-naive and IO-exposed samples, with tumor and stromal regions analyzed separately.

Resource selection function (RSF) analyses were performed in R (version 2025.09.2+418) using the spatstat package^32^ to evaluate associations between cellular localization and the surrounding collagen environment. The 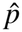 (rho-hat) function was used to estimate the relative intensity of CD8^+^ and PCK^+^ cell locations as a function of local collagen density. Collagen density was treated as a spatial covariate, allowing comparison of the collagen environments associated with each cell population between IO-naive and IO-exposed samples. Analyses were performed separately for tumor and stromal regions.

### 2.4 Quantification of Collagen Architecture and Orientation

Collagen fiber orientation was characterized from grayscale collagen IV channel images using the OrientationJ plugin in ImageJ^33, 34^. OrientationJ was used to generate hue–saturation–brightness (HSB/HSV) orientation maps, in which hue represents local orientation, saturation represents coherence, and brightness represents image energy. Collagen orientation distributions were summarized using angular histograms spanning -90^°^ to +90^°^, providing a quantitative description of the distribution and dominant directions of collagen organization within each tissue region.

Collagen images were additionally analyzed using CurveAlign (v5.0)^35^ to quantify collagen organization and alignment-related features. CurveAlign uses curvelet-based image analysis to characterize collagen fiber organization and provides quantitative measures of alignment within defined regions of interest. For each tissue core, collagen alignment was summarized using the alignment coefficient and the fraction of collagen classified as strongly aligned. Alignment maps were visualized using the analysis color scale, with red representing strongly aligned collagen, yellow representing intermediate alignment, and green representing weak or non-aligned collagen. Tumor and stromal cores were evaluated separately.

### 2.5 Model of tumor-immune interactions

Drawing inspiration from published mathematical models^36^, we described tumor–immune interactions in each core with a predator–prey model of the number of PCK^+^ tumor cells, *x*(*t*), and CD8^+^ T-cells, *y*(*t*):

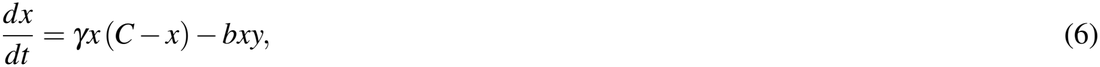

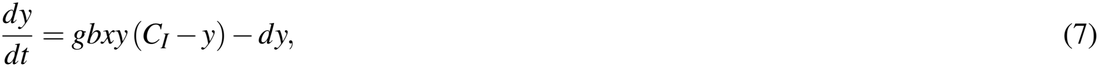

where *γ* is the tumor proliferation rate, *C* the tumor carrying capacity, *b* the kill rate, *g* the conversion efficiency of killing into CD8^+^ T-cell expansion, *C*_*I*_ the CD8^+^ T-cell carrying capacity, and *d* the CD8^+^ T-cell death rate.

Next, we assumed that each multiplex core sample is at its nontrivial steady state, *x*(*t* → ∞) = *x*^*\**^ *>* 0 and *y*(*t* → ∞) = *y*^*\**^ *>* 0. Setting Eqs. (6) and (7) to zero then gives

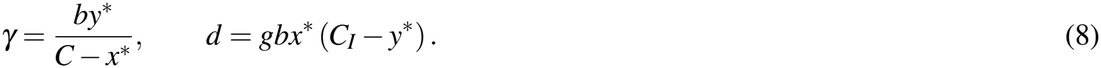

Because each multiplex core sample provides two steady-state densities but the model has six parameters, the data alone cannot determine all parameters uniquely. Eq. (8) shows that the data fix only the ratios *γ/b* = *y*^*\**^*/*(*C −x*^*\**^) and *d/*(*gb*) = *x*^*\**^(*C*_*I*_ *−y*^*\**^). Substituting these ratios back into the model gives

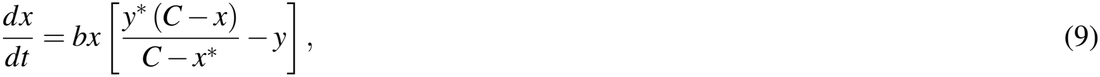

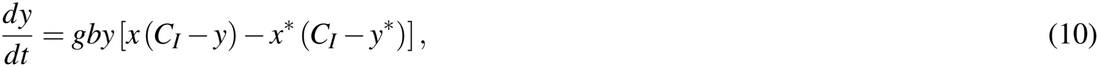

in which *b* and *gb* only rescale time and do not change the steady state. Since the imaging data are single snapshots without temporal information, these time scales cannot be identified, and the choice of *b* and *g* sets the time unit of the simulations rather than their outcome. The remaining parameters, *C* and *C*_*I*_, are constrained by the lattice: *C* by the maximum occupancy of one cell per site and *C*_*I*_ by the requirement *C*_*I*_ *>* max 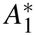 (see below). Moreover, because *γ* is proportional to *by*^*\**^*/*(*C −x*^*\**^), the ranking of cores by calibrated *γ* does not depend on the choice of *b*.

### 2.6 Extension to spatiotemporal model of tumor-immune interactions

To calibrate the model to the imaging data, we make two changes to the model: 1) extend the ordinary-differential equation to an integro-differential equation spatial framework using Lenia^37, 38^ and 2) convert cell counts to densities for calibration to core samples.

The Lenia framework extends the ordinary-differential equations by solving the same dynamics equations across a spatial integral (hence the integro-differential designation). Here, we use Heaviside step functions to represent a spatial neighborhood of a fixed radius surrounding each focal cell. Tumor cell count and immune cell count are both converted to a spatial, two-dimensional lattice grid, *A*_*i*_, where each pixel can contain at most a single cell: *x* → *A*_0_, *y* → *A*_1_. See Section S1.1 for general details on the Lenia framework.

We converted cell counts to densities on the same 128 *×* 128 lattice used in the spatial model. Each 1.5 mm *×* 1.5 mm core was mapped onto this lattice, so that one lattice site corresponds to approximately 11.7 *µ*m, about the size of a single cell. The density of cell type *i* was then

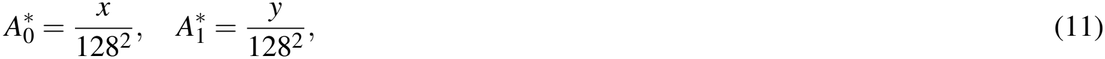

where *N*_*i*_ is the number of cells of type *i* in the core. We set *C* = 1.0, because a lattice site holds at most about one cell, and *C*_*I*_ = 0.5, which is larger than the CD8^+^ density of every core, so that 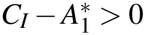 and the calibrated death rate *d* is positive. The kill rate and conversion efficiency were fixed at *b* = 6.0 and *g* = 1.5; as shown below, these values set the time scale of the dynamics but not the steady state.

For example, a low-CD8^+^ core (*x* = 622, *y* = 20) gave *γ* = 0.0076 and *d* = 0.170, whereas a high-CD8^+^ core (*x* = 236, *y* = 693) gave *γ* = 0.257 and *d* = 0.059. Relative to the low-CD8^+^ core, the high-CD8^+^ core required a higher *γ*, because more CD8^+^ T cells kill more tumor cells, and a lower *d*, because with fewer tumor cells to encounter, CD8^+^ T cells grow more slowly and must also die more slowly to remain at steady state.

### 2.7 Assessing three spatial hypotheses for immune exclusion

To test whether local interactions alone could reproduce the observed CD8^+^ positioning, we first used the Lenia framework that we previously developed for tumor–immune interactions^16^. In this model, the growth laws in Eqs. (6)–(7) act locally, and each cell type senses its neighbors through interaction kernels with ranges *R*_11_, *R*_12_, *R*_21_, and *R*_22_. Each simulation was initialized with the calibrated *γ* and *d* of one core and run on a 128 *×* 128 lattice.

To include the collagen network, we then used Particle Lenia from the same framework^16^, in which cells are represented as individual particles that move in response to their local environment. See Section S1.1 for general details on the Particle Lenia framework. In this extension, type IV collagen (COL4) acts as a physical barrier to CD8^+^ T-cell migration which is taken from each core’s image that reduces or redirects CD8^+^ movement. All other parameters, including the calibrated *γ* and *d*, were kept the same as in the Lenia model, so that any change in CD8^+^ positioning could be attributed to collagen-guided movement.

## 3 Result

### 3.1 Immunotherapy exposure is associated with increased CD8^+^ T-cell abundance but reduced CD8^+^–PCK^+^ proximity

We first asked whether previous exposure to immunotherapy changes both the number of CD8^+^ T cells and their position relative to PCK^+^ tumor cells in ccRCC. Multiplex immunofluorescence imaging of matched tumor and stromal cores from IO-naive and IO-exposed samples identified single-positive CD8^+^ T cells and PCK^+^ tumor cells, together with the surrounding collagen IV (COL4) network (Fig. 1a). In tumor cores, IO-exposed samples contained roughly sevenfold more CD8^+^ T cells than IO-naive samples (758.6 *±* 160.1 versus 102.2 *±* 26.3 cells per core; mean *±* SEM, n = 5 cores per group), whereas mean PCK^+^ cell counts were lower in IO-exposed (254.0 *±* 39.1 versus 562.6 *±* 121.0 cells per core) (Fig. 1b). As a result, the balance between the two populations reversed: CD8^+^ T cells outnumbered PCK^+^ cells in IO-exposed tumor cores, while PCK^+^ cells dominated in IO-naive cores. Stromal regions showed the same direction of change, with higher CD8^+^ counts in IO-exposed samples than in IO-naive samples (636.0 *±* 168.9 versus 235.8 *±* 160.7 cells per core), while PCK^+^ counts were similar between groups (161.8 *±* 51.5 versus 218.8 *±* 49.8 cells per core). However, the stromal difference was less consistent than in tumor cores due to the high variability between the cores. Thus, based on these outcomes prior IO exposure was associated with a higher abundance of CD8^+^, most clearly within tumor core samples. We next asked whether this larger immune presence was accompanied by closer proximity to tumor cells.

**Figure 1.**
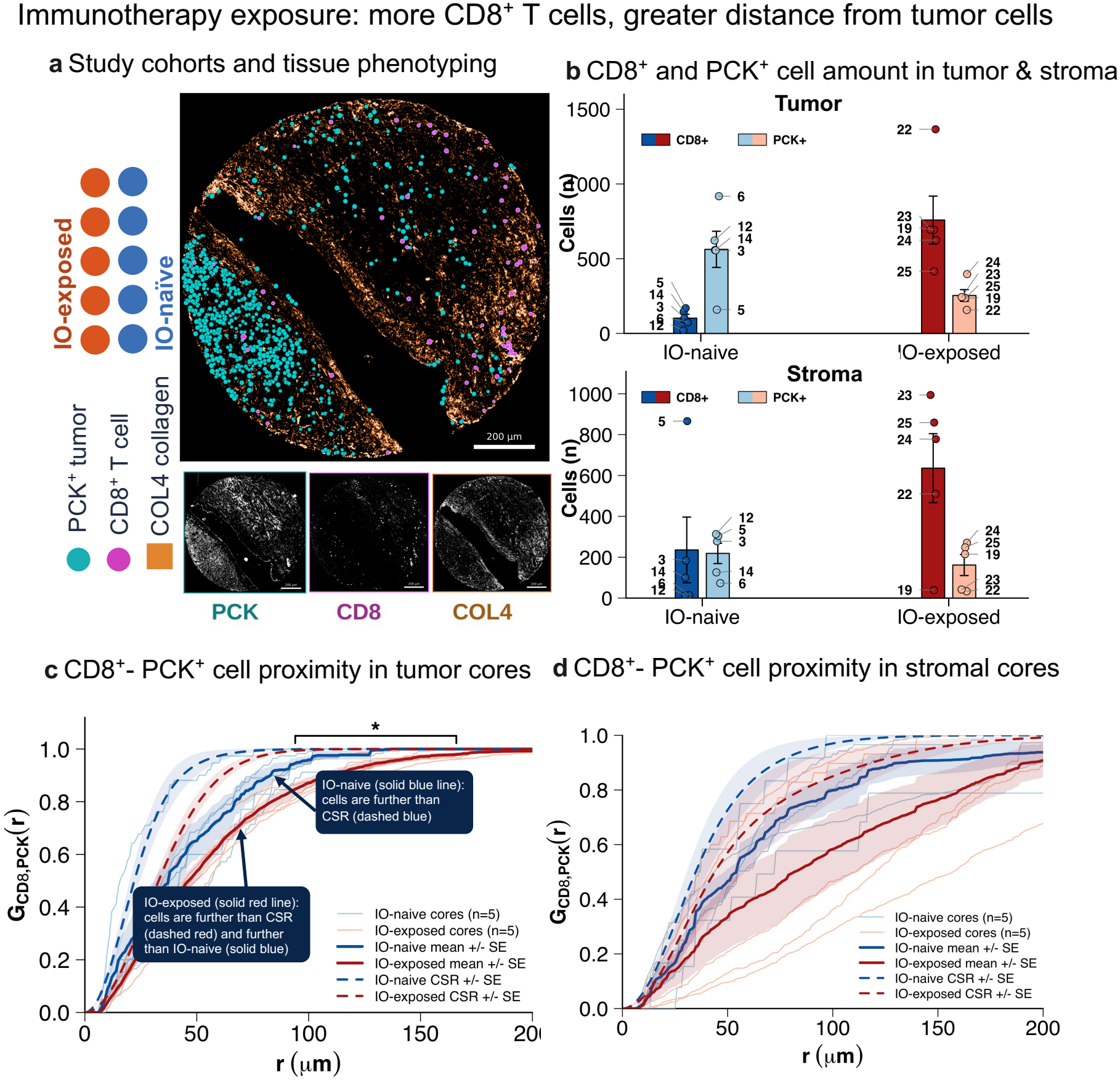
Immunotherapy exposure is associated with increased CD8^+^ T-cell abundance but reduced proximity to PCK^+^ tumor cells. **(a)** Multiplex immunofluorescence images show identification of single-positive CD8^+^ T cells and PCK^+^ tumor cells in tumor and matched stromal regions from IO-naïve and IO-exposed samples. **(b)** CD8^+^ and PCK^+^ cell counts per core in tumor and stromal regions for each group (five cores per group). Mean CD8^+^ counts in IO-naïve versus IO-exposed samples were 102.2 versus 758.6 in tumor and 235.8 versus 636.0 in stroma; mean PCK^+^ counts were 562.6 versus 254.0 in tumor and 218.8 versus 161.8 in stroma. **(c)** The Gcross-type nearest-neighbor cumulative distribution function, 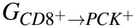(*r*), for tumor regions gives the probability that the nearest PCK^+^ cell to a CD8^+^ T cell lies within distance *r*. Curves show group means *±* 1 SEM; dashed lines show the corresponding group-averaged complete spatial randomness (CSR) expectations. The lower IO-exposed curve indicates greater CD8^+^–PCK^+^ nearest-neighbor distances. **(d)** The same *G*(*r*) analysis for stromal regions. IO-exposed samples show a similar overall tendency toward lower proximity, with greater between-core variability than in tumor regions.

To test whether higher CD8^+^ abundance brought T cells closer to tumor cells, we computed the directed cross-type nearest-neighbor function, 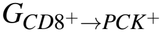 (*r*), which gives the probability that the nearest PCK^+^ cell to a CD8^+^ T cell lies within distance r. Lower values therefore indicate that CD8^+^ T cells sit farther from tumor cells. In tumor cores, the IO-exposed mean curve lay below the IO-naive curve across a variety of distances between these two cell types (Fig. 1c). For example, only 51% of CD8^+^ T cells in IO-exposed tumors had their nearest PCK^+^ tumor cell within 50 *µ*m, compared with 67% in IO-naive tumors, a difference of 16 percentage points. In other words, a smaller fraction of CD8^+^ T cells in IO-exposed tumors had a tumor cell nearby, and this reduced proximity persisted across much of the evaluated distance range rather than being confined to a single threshold. We next compared each group with its expectation under complete spatial randomness (CSR), the distribution expected if CD8^+^ and PCK^+^ cells were positioned independently of one another. In both IO-naive and IO-exposed tumor cores, the observed G-cross curves lay below their corresponding CSR curves over much of the evaluated distance range (Fig. 1c). This indicates that CD8^+^ T cells were farther from tumor cells than expected by chance, even before immunotherapy. However, the gap between observed and random curves was wider in IO-exposed tumors, suggesting that prior IO exposure was associated with a stronger departure from random mixing. Stromal regions showed a similar overall tendency, with the IO-exposed mean G-cross curve generally lying below the IO-naive curve (Fig. 1d). However, individual stromal cores varied far more than tumor cores, as shown by the wider SEM bands and the spread of the thin per-core curves. As a result, the difference in CD8^+^-PCK^+^ proximity between groups was less consistent in stroma than in the tumor compartment, and we focus primarily on tumor cores in the analyses that follow.

Together, these results show that prior immunotherapy exposure increased CD8^+^ T-cell abundance without bringing these cells closer to tumor cells. Although IO-exposed tumor cores contained roughly sevenfold more CD8^+^ T cells, these cells were positioned farther from PCK^+^ tumor cells, both relative to IO-naive tumors and relative to random mixing. This raised the question of whether the added distance was spread evenly across all CD8^+^ T cells or concentrated in a subset positioned far from tumor cells.

### 3.2 IO-exposed tumor cores show stronger CD8^+^ T-cell exclusion in tumor cores

The G-cross analysis showed that CD8^+^ T cells in IO-exposed tumors were, on average, farther from tumor cells, but it did not reveal this added distance affected all CD8^+^ cells equally or only affected a subset. To separate these possibilities, we defined an exclusion index, E(q), based on the distribution of distances from each CD8^+^ T cell to its nearest PCK^+^ tumor cell. For a given quantile q, E(q) is the ratio of the observed distance at that quantile to the distance expected under CSR (Fig. 2a). Thus, E(0.25) describes the CD8^+^ T cells closest to tumor cells, E(0.9) describes those farthest away, and E(q) = 1 corresponds to random mixing.

**Figure 2.**
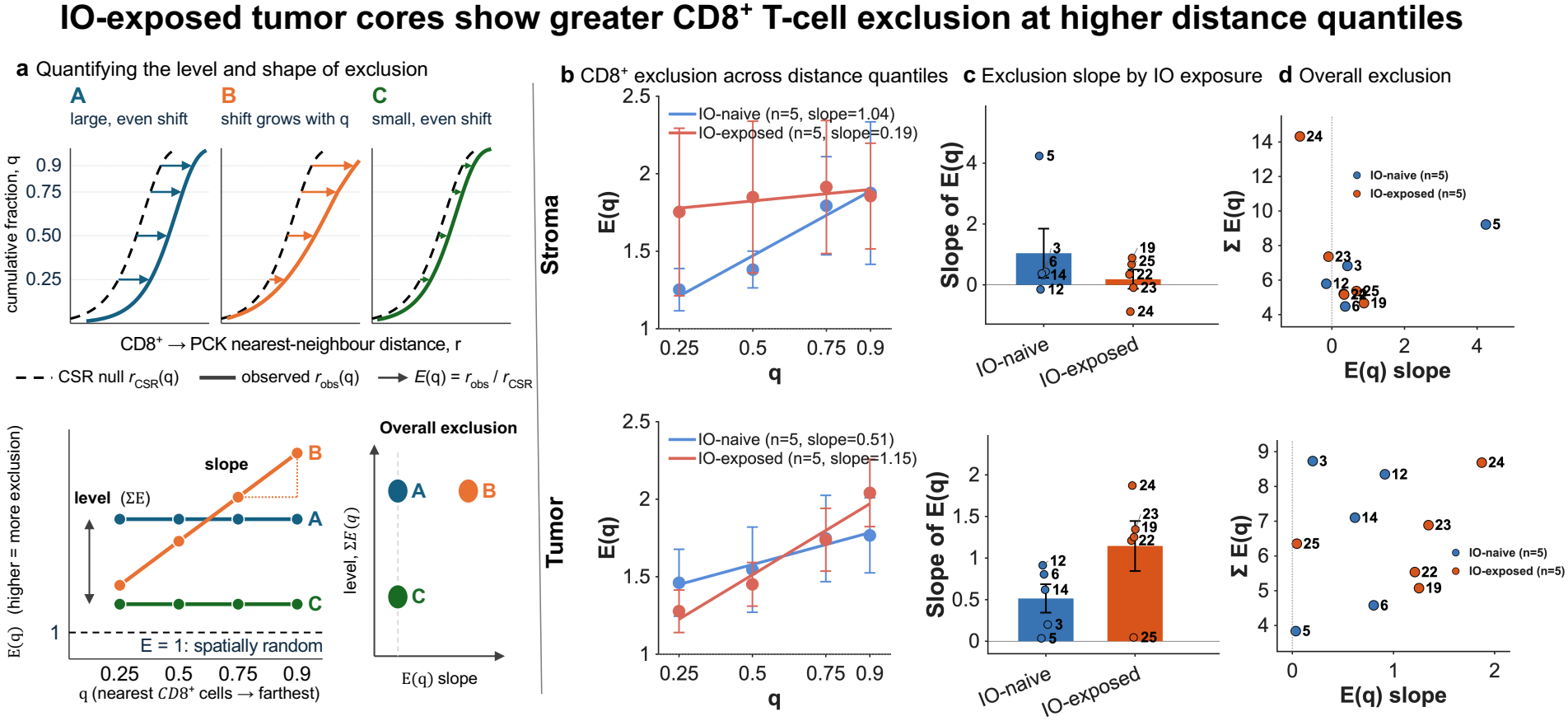
IO-exposed tumor cores show greater CD8^+^ T-cell exclusion at higher distance quantiles. **(a)** Schematic of quantile-based exclusion analysis. The upper diagram compares the observed CD8^+^-to-nearest-PCK^+^ distance distribution with its complete spatial randomness (CSR) expectation; arrows illustrate the distance gap at selected quantiles *q*. The lower diagram shows how the exclusion index *E*(*q*) separates overall exclusion level from its dependence on quantile: larger values indicate greater exclusion, and *E*(*q*) = 1 is the CSR reference. **(b)** Mean *E*(*q*) profiles across *q* = 0.25, 0.5, 0.75, and 0.9 for IO-naïve (blue) and IO-exposed (orange) cores, with stromal results above and tumor results below. Points show group means *±* SE (*n* = 5 cores per group); lines show linear fits. The steeper IO-exposed tumor profile indicates greater exclusion toward the far tail of the distance distribution. **(c)** Average fitted *E*(*q*) slopes by treatment group for stroma (top) and tumor (bottom). **(d)** Core-level relationship between exclusion slope and overall exclusion, summarized as ∑_*q*_ *E*(*q*), for stroma (top) and tumor (bottom). Each point represents one core; colors distinguish IO-naïve and IO-exposed samples.

In both stromal and tumor cores, E(q) was greater than 1 at every quantile (Fig. 2b). CD8^+^ T cells were therefore positioned farther from PCK^+^ cells than expected by chance, regardless of treatment history. The two compartments, however, differed in how exclusion changed with q. In stroma, IO-exposed cores showed a high and nearly flat profile (slope = 0.19), whereas IO-naive cores started lower and rose more steeply (slope = 1.04), although a single core strongly influenced this IO-naive slope (Fig. 2c, top). In tumor cores, the pattern was reversed. IO-naive tumors showed a modest increase (slope = 0.51), whereas IO-exposed tumors rose more than twice as steeply (slope = 1.15) (Fig. 2c, bottom). Thus, in tumor cores, prior IO exposure was associated with a steeper exclusion profile, meaning that exclusion increased more rapidly toward the CD8^+^ T cells farthest from tumor cells. To check this difference at the level of individual cores, we plotted the overall exclusion level, ∑_*q*_ *E*(*q*), against the slope for each core (Fig. 2d). In stroma, the two groups did not separate, and the spread was driven mainly by two outlying cores(Fig. 2d, top). In tumor cores, ∑_*q*_ *E*(*q*) covered a similar range in both groups, but four of five IO-exposed cores had steeper slopes than any IO-naive core (Fig. 2d, bottom). Thus, in tumor cores, prior IO exposure changed the shape of exclusion more than its overall level.

### 3.3 A density-calibrated spatial model reproduces the level of exclusion but not its slope

To test whether a spatial model of tumor–immune interactions could reproduce these exclusion profiles, we used the Lenia model, in which tumor growth, CD8^+^ expansion, and their interactions each depend on cell densities averaged over a local neighborhood of defined size (Methods, Fig. 3a). Each tumor core was simulated with the model calibrated to its observed cell densities and positions. In this model, PCK^+^ and CD8^+^ cells occupy lattice sites, and the birth or death of each cell depends on local averages of both populations over circular neighborhoods. We varied the two cross-population interaction ranges, *R*_12_ and *R*_21_, and for each group selected the pair that best reproduced the observed *E*(*q*) profile (Fig. 3b, c). The best fits were *R*_12_ = 30 and *R*_21_ = 70 for IO-naive cores, and *R*_12_ = 5 and *R*_21_ = 40 for IO-exposed cores. At these values, the model was close to the observed overall exclusion, ∑_*q*_ *E*(*q*), in both groups (Fig. 3d, left). It also captured the slope in IO-naive cores but not in IO-exposed cores, where the modeled profile was nearly flat while the observed profile rose steeply (Fig. 3d, right). As a result, in IO-exposed cores the model overestimated exclusion at the lowest quantile and underestimated it at the higher quantiles (Fig. 3e). Thus, local interactions calibrated to cell densities explained how strongly CD8^+^ T cells were excluded overall, but not the tail of CD8^+^ T cells (the remaining 10% of T cells at maximum distances from PCK) that made exclusion steeper in IO-exposed tumors.

**Figure 3.**
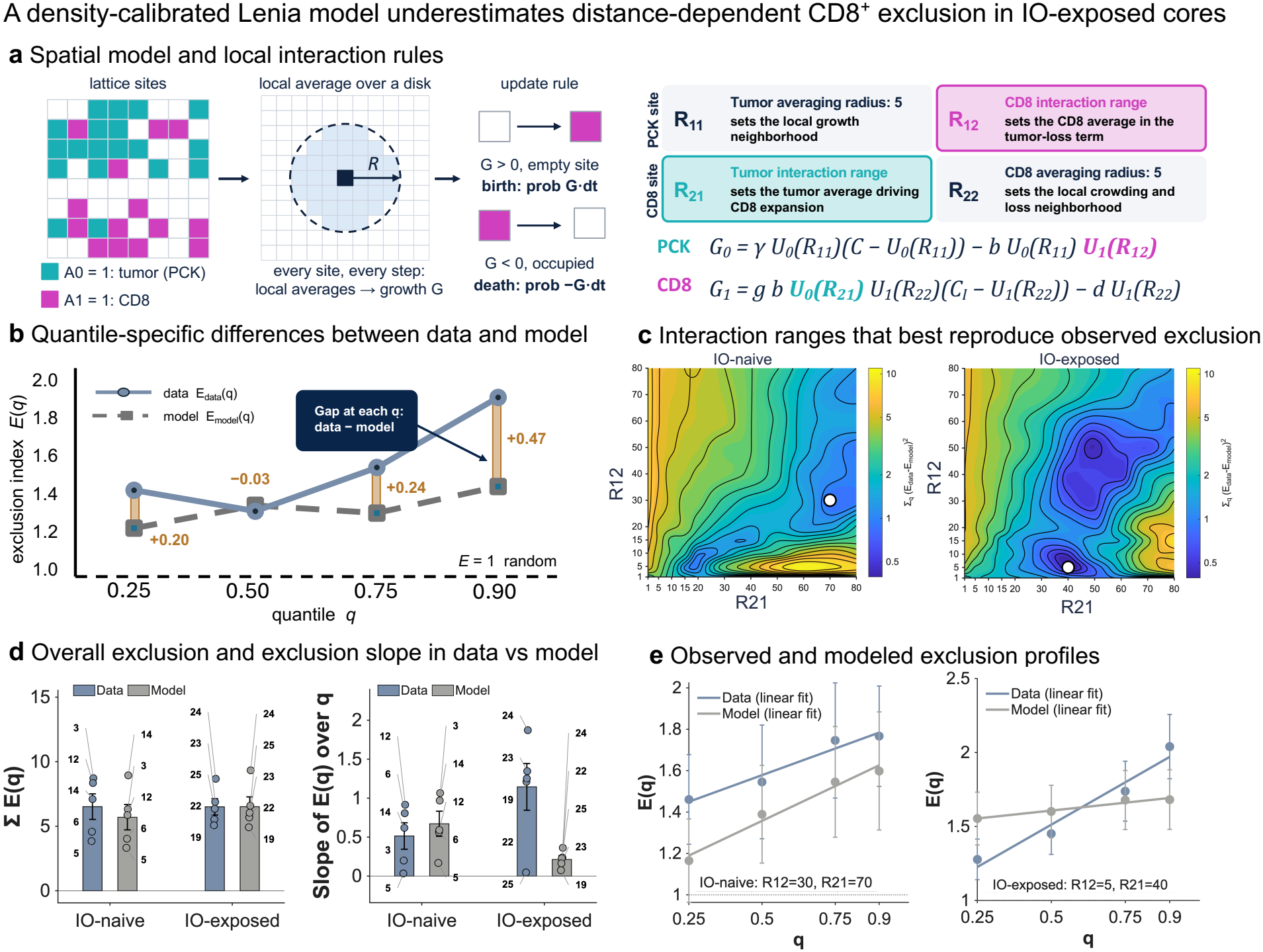
A density-calibrated Lenia model reproduces overall CD8^+^ exclusion but underestimates its distance dependence in IO-exposed cores. **(a)** Schematic of the lattice-based model and local update rules. PCK^+^ tumor cells (teal) and CD8^+^ cells (magenta) occupy lattice sites; local averages over circular neighborhoods determine growth and the probabilities of cell birth or death. The within-population averaging radii *R*_11_ and *R*_22_ are set to 5, while *R*_12_ and *R*_21_ define the cross-population interaction ranges. **(b)** Observed (solid line, circles) and modeled (dashed line, squares) exclusion index *E*(*q*) at quantiles *q* = 0.25, 0.5, 0.75, and 0.9. *E*(*q*) is the quantile of CD8^+^-to-nearest-PCK^+^ distance normalized by its expectation under complete spatial randomness (CSR); the horizontal dashed line at *E* = 1 marks the CSR reference. Orange annotations indicate the data-minus-model difference at each quantile. **(c)** Fit error across the *R*_21_ (horizontal) and *R*_12_ (vertical) interaction ranges for IO-naïve (left) and IO-exposed (right) cores, shown on a log color scale; white circles mark the best-fitting parameter pairs. **(d)** Data and model summaries of overall exclusion (sum of *E*(*q*); left) and the slope of *E*(*q*) across quantiles (right). The model reproduces the overall exclusion level in both groups but underestimates the slope in IO-exposed cores. **(e)** Observed and modeled *E*(*q*) profiles at the best-fitting parameter pairs in (c), shown separately for IO-naïve and IO-exposed cores. Points show group means *±* SE (*n* = 5 cores per group), and lines show linear fits. In IO-exposed cores, the model underestimates exclusion at the higher quantiles.

### 3.4 COL4 organization and cell positioning differ after immunotherapy

Because the density-calibrated model could not reproduce the steep exclusion profile in IO-exposed tumor cores, we next examined COL4 organization as a possible source of this difference.

In tumor cores, the IO-exposed group exhibited similar COL4 orientation and alignment patterns as the IO-naive group (Fig. S1a). In stromal cores, the orientation distributions were broader and largely overlapped between groups (Fig. S1b). However, quantification of the orientation distributions using kurtosis revealed no statistically significant differences between IO-naive and IO-exposed samples in either tumor or stromal cores (Fig. S1c,d). These findings suggest that the directional organization of COL4 is largely comparable between the two groups.

We then compared cell densities across local COL4 density, measured within one cell diameter of each cell. In IO-exposed tumor cores, CD8^+^ T-cell density was highest in the lowest-COL4 neighborhoods and decreased as COL4 increased, whereas in IO-naive cores CD8^+^ density remained low across COL4 levels (Fig. 4a). PCK^+^ tumor-cell density showed the opposite shift. In IO-naive cores, it peaked in low-COL4 neighborhoods, whereas in IO-exposed cores it peaked at higher COL4 levels (Fig. 4b). Thus, after immunotherapy, CD8^+^ T cells were concentrated in collagen-poor regions, while tumor cells shifted toward collagen-richer regions.

**Figure 4.**
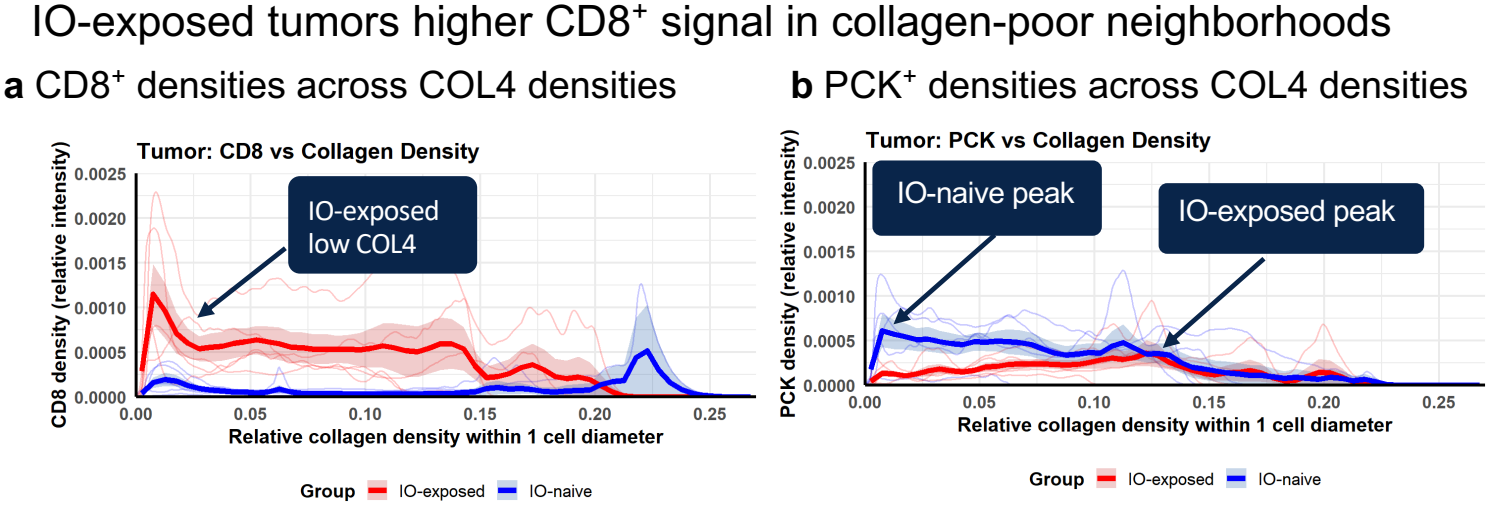
IO-exposed tumors show higher CD8^+^ densities in collagen-poor neighborhoods. **(a)** CD8^+^ T-cell density across local COL4 density, measured within one cell diameter, in tumor cores. In IO-exposed cores, CD8^+^ density is highest in the lowest-COL4 neighborhoods and decreases as local collagen density increases, whereas the IO-naive profile remains comparatively low across the evaluated range. **(b)** PCK^+^ tumor-cell density across local COL4 density in tumor cores. The IO-naive profile peaks at lower COL4 density, whereas the IO-exposed profile shifts toward higher COL4 density.

### 3.5 COL4-guided CD8^+^ movement model recovers the far tail of exclusion

To test whether COL4 organization could account for the remaining gap, we extended the model with Particle Lenia^16^, in which CD8^+^ T cells move along the local COL4 orientation measured in each core (Methods, Fig. 5a). A move was blocked if the target site was occupied, for example by a tumor cell, or lay outside the core edge. We again varied *R*_12_ and *R*_21_ for each group (Fig. 5b). Both groups fit best at *R*_12_ *≈* 50, whereas *R*_21_ decreased from the upper edge of the sweep (*R*_21_ = 80) in IO-naive cores to *R*_21_ *≈* 30 in IO-exposed cores. At these values, the model reproduced the rise of *E*(*q*) with *q* in both groups (Fig. 5c). It matched the overall exclusion level in both groups and the slope in IO-naive cores (Fig. 5d). In IO-exposed cores, the modeled slope was steeper than in the density-calibrated model (Fig. 3d) but remained below the observed slope. The model also reproduced the observed G-cross functions. Simulated *G*_*CD*8→*PCK*_(*r*) rose more slowly than expected under CSR in both groups, as in the data (Fig. 6a), and agreed closely with the observed curves (*R*^2^ = 0.988 and 0.959 for IO-naive and IO-exposed cores; Fig. 6b). When each core was fitted separately, the best-fitting interaction ranges of IO-exposed cores clustered in a narrow region, whereas those of IO-naive cores were spread across the parameter space (Fig. 6c). Thus, adding COL4-guided CD8^+^ movement reduced the gap between model and data, particularly in the far tail of the CD8^+^ distance distribution, although it did not fully close it in IO-exposed cores.

**Figure 5.**
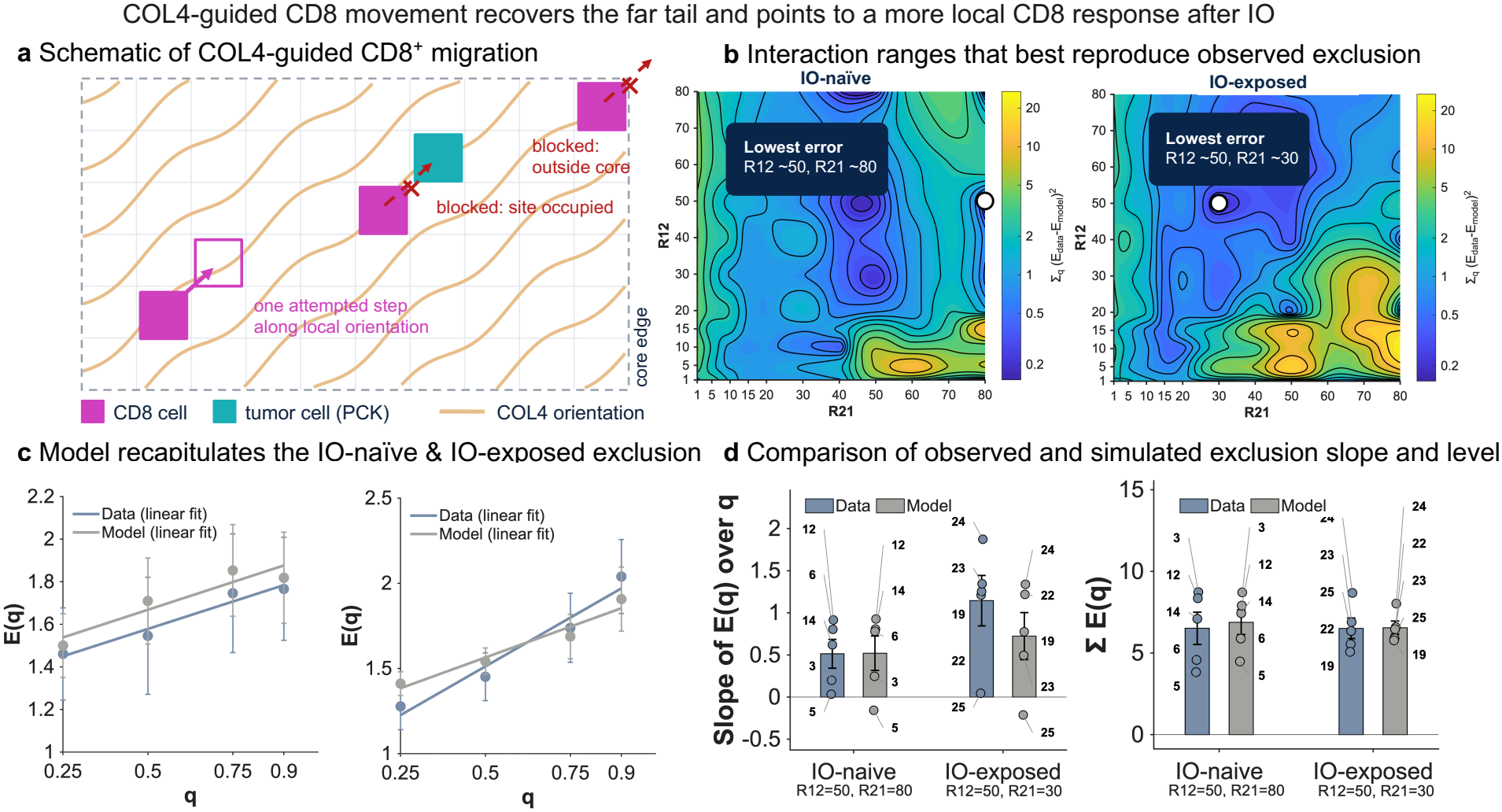
COL4-guided CD8 movement recovers the far tail and points to a shorter-range CD8 response after IO. (a) Schematic of COL4-guided migration. At each step, a CD8^+^ cell (magenta) tries to move to a neighboring lattice site along the local COL4 orientation (tan lines) [from the COL4 channel of each core]. The move is blocked if the target site is occupied, for example by a PCK^+^ tumor cell (teal), or lies outside the core edge (dashed line). **(b)** Model error over the (*R*_21_, *R*_12_) plane for IO-naïve (left) and IO-exposed (right) cores. *R*_12_ is the CD8^+^ effector reach (how far CD8^+^ cells act on tumor cells), and *R*_21_ is the CD8^+^ response range (how far CD8^+^ cells respond to tumor cells). *E*(*q*) is the *q*-th quantile of the distance from each CD8^+^ cell to its nearest PCK^+^ cell, divided by its expected value under complete spatial randomness (CSR). Error is the squared difference between observed and simulated *E*(*q*), summed over *q* = 0.25, 0.5, 0.75 and 0.9, and shown on a log color scale. Contours mark iso-error levels, and white dots mark the minima. Both groups fit best at *R*_12_ *≈* 50. *R*_21_ falls from the upper edge of the sweep (*R*_21_ = 80) in IO-naïve cores to *R*_21_ *≈* 30 in IO-exposed cores. **(c)** Observed (blue) and simulated (orange) *E*(*q*) at each group’s best fit are shown **(b)**, with linear fits. Points show group means *±* SE, *n* = 5 cores per group. In both data and model, *E*(*q*) rises with *q*, so exclusion grows toward the far tail of the distance distribution. **(d)** Slope of *E*(*q*) over *q* (left) and summed level Σ*E*(*q*) (right) for data and model. Bars show group means *±* SE, and circles show individual cores. The model matches the exclusion level in both groups and the slope in IO-naïve cores.

**Figure 6.**
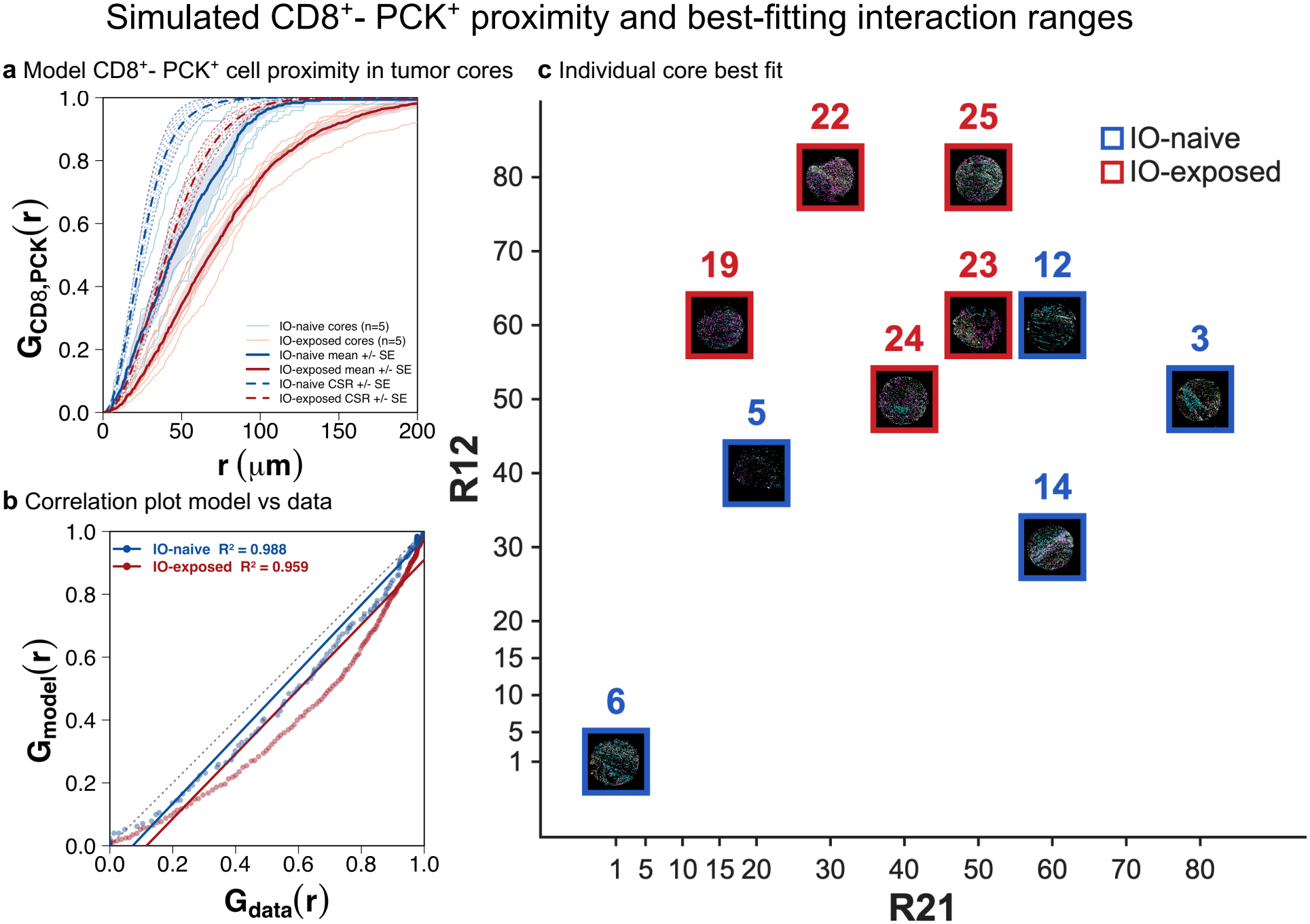
COL4-guided CD8 movement recovers the far tail and points to a shorter-range CD8 response after IO. **(a)** Simulated cross-type nearest-neighbor function *G*(*r*), the fraction of CD8^+^ cells whose nearest PCK^+^ cell lies within distance *r*. Thin lines show each core (*n* = 5 per group). Thick lines show group means *±* SE (shaded), and dashed lines show the CSR expectation *±* SE. In both groups, *G*(*r*) rises more slowly than under CSR, so CD8^+^ cells sit farther from tumor cells than expected by chance. **(b)** Simulated versus observed *G*(*r*) at matched *r* for IO-naïve (left; *R*^2^ = 0.988) and IO-exposed (right; *R*^2^ = 0.959) cores. Solid lines are least-squares fits, and dotted lines mark identity. **(c)** Best-fitting interaction ranges (*R*_21_, *R*_12_) for individual cores, with IO-naïve cores in blue and IO-exposed cores in red.

Finally, we compared the three model variants against the same data (Fig. 7). The well-mixed ODE, which has no spatial structure, missed both the level and the slope of exclusion. Adding local interaction kernels reproduced the level but not the slope, and adding COL4-guided CD8^+^ movement captured both, with fit error decreasing as spatial structure was added.

**Figure 7.**
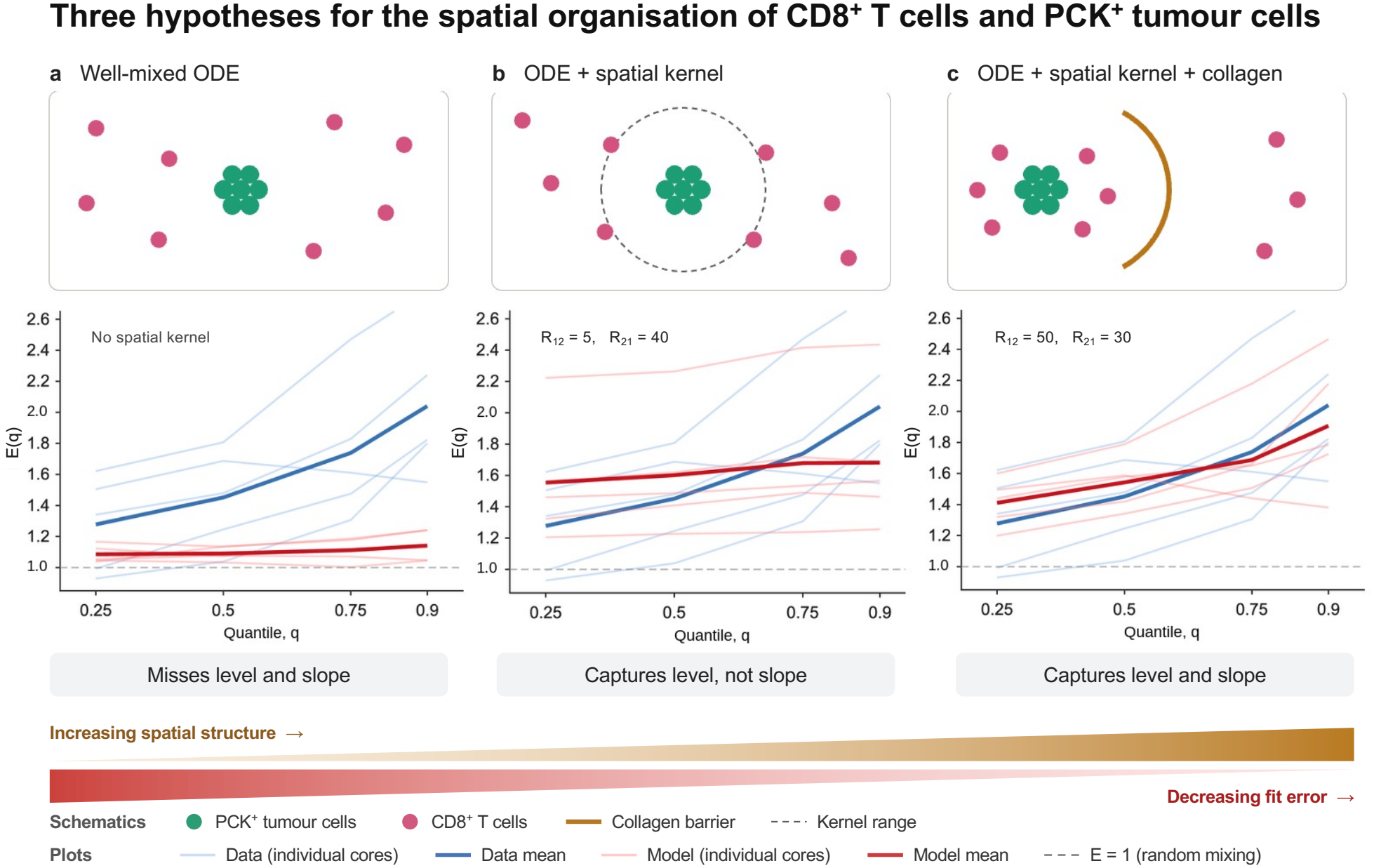
Three spatial hypotheses for CD8^+^ and PCK^+^ cell organization and immune exclusion. Spatial structure increases from left to right. The upper schematics show tumor cells (green), CD8^+^ T cells (magenta), the interaction-kernel range (dashed circle), and collagen (gold). The lower plots compare the quantile-specific exclusion index *E*(*q*) across *q* = 0.25, 0.5, 0.75, and 0.9. **(a)** The well-mixed ODE has no spatial fit and uses *E*(*q*) = 1 as its reference. **(b)** The ODE-plus-kernel model incorporates local interactions and fits the overall level of *E*(*q*) but not its quantile-dependent slope. **(c)** The ODE-plus-kernel-plus-collagen model incorporates collagen structure and better captures both the level and slope of the observed exclusion profile.

## 4 Discussion

This study combined multiplex imaging of patient tissue with spatial model calibration to ask how the number of CD8^+^ T cells and their position relative to tumor cells change after immunotherapy in ccRCC. IO-exposed tumor cores contained roughly sevenfold more CD8^+^ T cells than IO-naive cores, yet these cells were positioned farther from PCK^+^ tumor cells, both relative to IO-naive tumors and to random mixing (Fig. 1). The quantile-based exclusion index analysis added a second dimension to this result. In IO-exposed tumor cores, exclusion increased more steeply toward the CD8^+^ T cells farthest from tumor cells, while its overall level was similar between groups (Fig. 2). Thus, more CD8^+^ T cells did not mean more contact with tumor cells^7, 29^, and a single average measure of exclusion would have missed this difference.

The same distinction between level and shape also proved useful for testing models with different assumptions about spatial interactions and collagen-driven immune exclusion. Calibrating the population model to observed cell densities fixed the steady state of each core, but densities alone cannot distinguish between different spatial interaction rules, and longitudinal data are not available to do so. We therefore used the exclusion profile as an additional constraint. Previous studies have used spatial statistics and topological summaries mainly to characterize patterns produced by agent-based models^23, 24^, whereas here we used these statistics to compare models directly with patient tissue. The density-calibrated Lenia model^16^, which includes local interaction kernels but no physical barrier, reproduced the overall level of exclusion but underestimated its slope in IO-exposed cores (Fig. 3). Thus, a model can agree with the data at the population level and still miss the spatial arrangement of cells^26–28^, and this mismatch pointed to a missing mechanism.

COL4 organization offered a candidate mechanism for this gap^11, 12, 15^. Unlike fibrillar collagen type I (COL1), collagen type IV (COL4) is a major structural component of basement membranes and may regulate immune cell infiltration through distinct mechanisms. Aberrant COL4 deposition and organization may restrict leukocyte extravasation at the vascular basement membrane or limit immune cell penetration into tumor nests. Although we found no significant differences in COL4 directional organization between IO-naive and IO-exposed samples, COL4 architecture may still influence the spatial distribution and accessibility of CD8^+^ T cells to tumor cells. In IO-exposed tumor cores, CD8^+^ T-cell density peaked in low-COL4 regions, whereas PCK^+^ tumor-cell density peaked at higher COL4 levels than in IO-naive cores (Fig. 4). Dense collagen may therefore act as an enemy-free space^39^ for tumor cells after immunotherapy, a region where tumor cells persist because CD8^+^ T cells rarely reach it. This agrees with observations in other solid tumors that matrix architecture guides T cell migration and can keep T cells away from tumor regions^13, 18^. We therefore added COL4-guided CD8^+^ movement using Particle Lenia^16^. With this addition, the model matched the exclusion level in both groups and the slope in IO-naive cores, and it reproduced the observed G-cross curves (*R*^2^ = 0.988 and 0.959 for IO-naive and IO-exposed cores), although it still underestimated the exclusion slope in IO-exposed cores (Fig. 5). The best fit also gave a smaller tumor interaction range in IO-exposed than in IO-naive cores (*R*_21_ *≈* 30 versus 80), whereas the CD8^+^ interaction range was similar at the group level.

As a limitation of this study, the images were static and two-dimensional and provide no information about how cells move or change over time. This led us to calibrate the model at steady state, which fixes the ratios of cellular rates but not their absolute values (Methods). The cohort was also small and treatment regimens varied^15^, so we also examined individual cores (Fig. 2d) to check that the group differences were not driven by a single sample. Finally, improved agreement with COL4-guided movement does not prove that collagen causes exclusion. Comparing three model variants against the same data (Fig. 7) narrows the candidate mechanisms, but perturbation of collagen organization and validation in larger cohorts will be needed to establish causality. Larger cohorts would also allow us to test whether the model-derived interaction ranges, which separated IO-naive and IO-exposed cores when fitted individually (Fig. 6c), can serve as mechanistic features for classifying tumors and predicting their response to immunotherapy.

In summary, prior immunotherapy in ccRCC was associated with more CD8^+^ T cells but not with closer contact with tumor cells, and the change appeared mainly in the shape of exclusion rather than its level. Spatial models calibrated to patient images suggest that COL4 organization may contribute to this pattern by guiding where CD8^+^ T cells move^15, 16^. Targeting collagen architecture may therefore be a way to improve how immune cells reach tumor cells after immunotherapy^11, 12^.

## Acknowledgments

The authors gratefully acknowledge funding by the National Cancer Institute via the Cancer Systems Biology Consortium (CSBC) U54CA274507; and Moffitt Cancer Center support from the Center of Excellence for Evolutionary Therapy; and the Moffitt Cancer Center’s Cancer Biology & Evolution Program pilot award.

## S1 Supplementary Info

### S1.1 Brief general description of the Lenia framework

Lenia extends an ordinary differential equation model to include spatial interactions by letting each cell respond only to cell densities within a defined size of local neighborhood^16^. Here we summarize the general framework.

Lenia is defined on a two-dimensional lattice *L ⊂* ℝ^2^. Each lattice location **x** holds a cell density **A**^*t*^ (**x**) *∈* [*A*_min_, *A*_max_] at time *t*, which is updated as

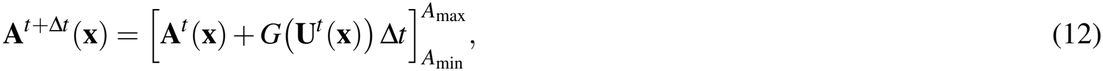

where *G* is the growth function, which depends on the local density potential **U**^*t*^ (**x**) defined below. For tumor cells, *A*_min_ = 0 and *A*_max_ = *C*, the carrying capacity of a lattice location. The density potential is the density in the neighborhood *N* of **x**, weighted by an interaction kernel **K**:

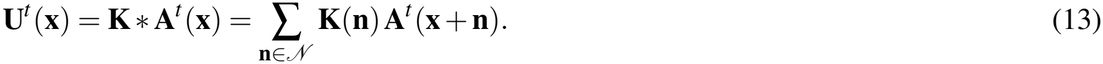

We used a disk-shaped kernel of radius *R*,

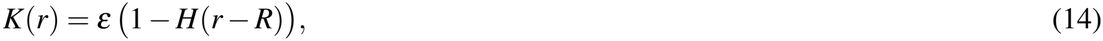

where *r* is the distance from the focal location, *H* is the Heaviside function, and *ε* normalizes the kernel to sum to one. Thus, **U**^*t*^ (**x**) is the average density within distance *R* of **x**. A kernel that covers the whole domain recovers the well-mixed ODE, and a small kernel gives local interactions similar to those in agent-based models.

Particle Lenia extends this framework off-lattice by tracking individual cells rather than grid-based densities^16^. Each cell *i* has a position **p**_*i*_ = (*x, y*) that moves according to the local gradients of a cell–cell energy field **E** and a microenvironment field **M**:

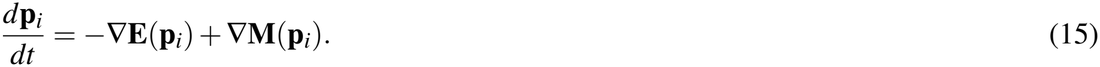

The first term describes adhesion and repulsion between cells, and the second describes directed movement guided by the surrounding tissue, such as collagen fibers. Cells still interact through kernels of defined radius, so the interaction ranges *R*_*i j*_ keep the same meaning as in the lattice model.

**Figure S1.**
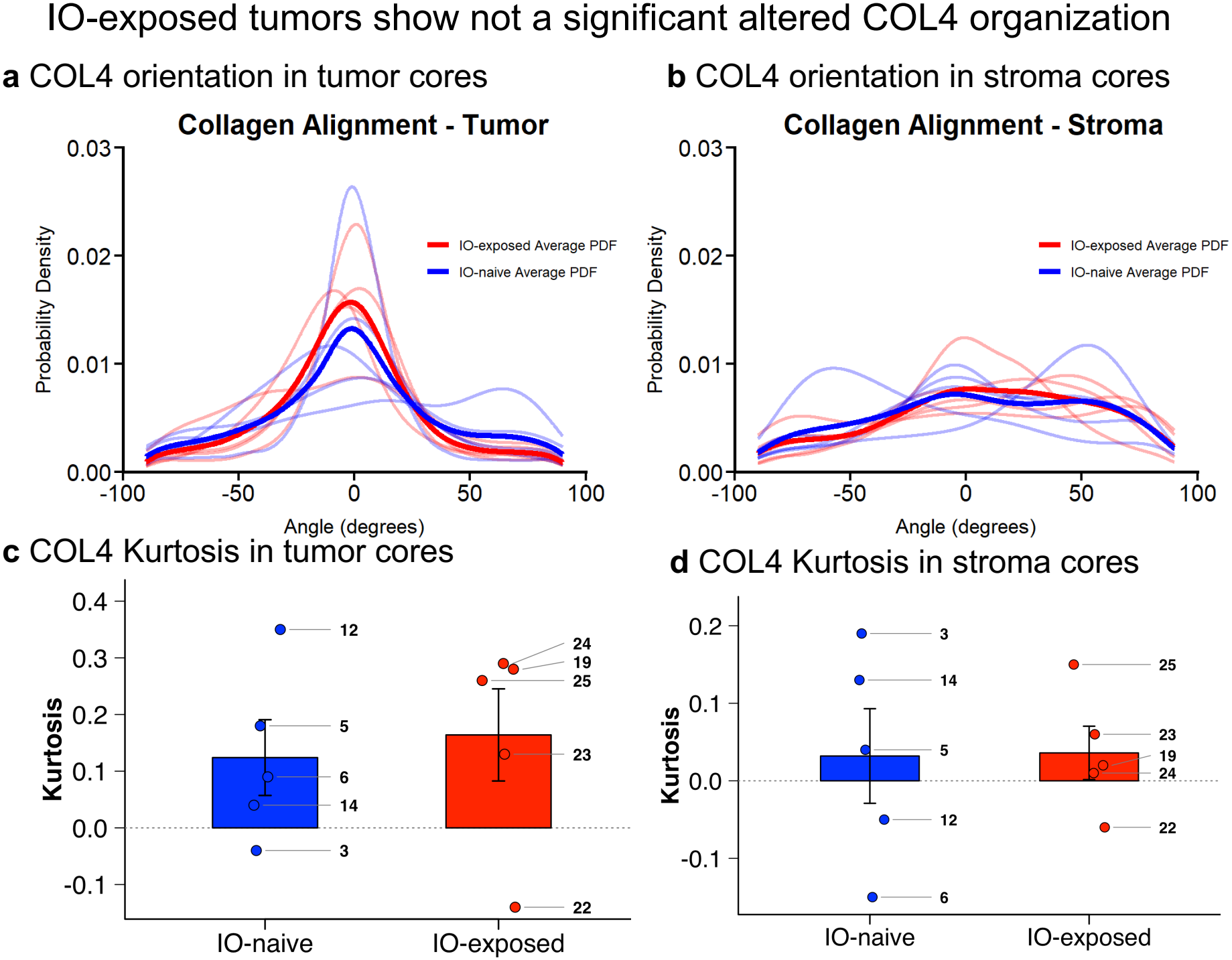
COL4 organization in tumor and stromal cores is not significantly altered following IO exposure. **(a, b)** Probability density distributions of COL4 orientation angles in tumor (a) and stromal (b) cores from IO-naive (blue) and IO-exposed (red) samples. Thin curves represent individual cores (*n* = 5 per group), while thick curves represent the corresponding group-average distributions. Tumor cores exhibit a more pronounced peak around the dominant collagen orientation than stromal cores, indicating greater collagen alignment. **(c, d)** Kurtosis of COL4 orientation distributions in tumor (c) and stromal (d) cores. Although IO-exposed tumor cores exhibit a modest increase in mean kurtosis, no statistically significant differences are observed between IO-naive and IO-exposed groups in either compartment.

